# Acoustic disturbance and short-term information use in zebrafish: behavioural responses across repeated trials

**DOI:** 10.64898/2026.11.29.769966

**Authors:** Zahra Samandar, Anuradha Bhat, Saeed Shafiei Sabet

## Abstract

Anthropogenic noise can alter fish behaviour, but its effects on choices involving previously encountered social cues remain unclear. We examined behavioural responses and first-arm choices in adult zebrafish (*Danio rerio*) across three consecutive T-maze trials. Ninety fish completed testing under quiet conditions throughout, noise throughout, or quiet conditions followed by noise in the final trial. A video of conspecifics was associated with the red arm during the first two trials and concealed during the third. We measured latency to reach the decision zone, time in the social area, arm switching, freezing duration, and first-arm choice. Fish exposed to noise throughout spent less time in the social area than fish maintained under quiet conditions during the first two trials; no between-treatment difference was detected in the third. Red-arm choice increased across trials, but neither the treatment effect nor the treatment-by-trial interaction was significant. Latency, arm switching, and freezing showed no significant between-treatment differences within individual trials. These findings indicate that acoustic exposure was associated with altered occupancy of a social-stimulus zone without a detectable effect on initial arm choice. However, the design does not isolate memory from colour-associated responding, social attraction, or changes in the testing context.

## Introduction

Anthropogenic noise is an increasingly recognized environmental stressor in aquatic ecosystems, arising from shipping, recreational boating, resource extraction, construction, and other industrial and coastal activities (Slabbekoorn et al., 2010; Duarte et al., 2021). Sound provides fishes with information about their surroundings, contributing to communication, predator and prey detection, orientation, and habitat selection (Popper and Hawkins, 2019). Changes in underwater acoustic conditions may therefore affect how fishes perceive and respond to environmental information. Studies have documented behavioural and physiological effects of anthropogenic noise, including altered swimming speed and group cohesion in zebrafish (Neo et al., 2015), increased foraging errors and reduced efficiency in three-spined sticklebacks (Purser and Radford, 2011), elevated cortisol secretion in European freshwater fishes (Wysocki et al., 2006), and changes in parental care and reproductive success in reef fishes (Nedelec et al., 2022). Noise may also interfere with the detection of biologically relevant acoustic signals through auditory masking, potentially disrupting communication between conspecifics (Vasconcelos et al., 2007; Codarin et al., 2009).

Animals acquire and retain information from their surroundings to guide decisions relevant to survival and reproduction. Animal cognition encompasses the processes involved in acquiring, processing, and using information to select among behavioural alternatives (Shettleworth, 2010; Ebbesson and Braithwaite, 2012). In fishes, these abilities contribute to foraging, predator avoidance, spatial navigation, and social interactions, including the use of information acquired from conspecifics (Brown and Laland, 2003; Bshary et al., 2014). For example, cichlids can infer social rank by observing interactions between other individuals (Grosenick et al., 2007), while zebrafish can acquire information about escape routes by following knowledgeable conspecifics (Lindeyer and Reader, 2010). Retaining previously acquired information is therefore relevant to subsequent decision-making. Short-term memory, involving the temporary retention of information that influences subsequent behaviour (Shettleworth, 2010), has been investigated in zebrafish through spatial and associative learning tasks (Pather and Gerlai, 2009; Karnik and Gerlai, 2012; Spence et al., 2011). Evidence also indicates that adult zebrafish retain recently acquired social and spatial information: Jia et al. (2014) demonstrated short-term memory retention in adult zebrafish responding to animated conspecifics, even at the longest interstimulus interval tested (16 min), while Fernandes et al. (2015b) found that fish preferred a previously rewarded location when the location of a social reward remained fixed or changed randomly, with stronger preference under fixed-location conditions. These findings indicate that zebrafish can retain recently acquired information and use it to guide subsequent choices, providing a basis for investigating decisions when the original sensory cue is no longer available.

Although behavioural effects of anthropogenic noise on fishes are relatively well documented, its consequences for cognitive processes remain less clearly understood. Overt behavioural changes do not necessarily reflect alterations in learning or memory, yet noise exposure has been associated with changes in cognitive performance. Ferrari et al. (2018) found that boat noise interfered with predator learning in juvenile coral reef fishes, while de Souza et al. (2022) reported reduced memory retention and increased anxiety-like responses in dusky damselfish (*Stegastes fuscus*) exposed to high-intensity music. Duan et al. (2026) also reported altered spatial preference and swimming patterns in juvenile black rockfish following prolonged noise exposure in T-maze tests. However, findings are not consistent across studies: Leduc et al. (2021) found no significant differences in spatial cognitive performance among acoustic treatments in sergeant major (*Abudefduf saxatilis*), despite increased shelter use and reduced exploration in noise-exposed fish. Ghobeishavi et al. (2026) reported reduced target-arm occupancy in adult zebrafish during a noise-free probe trial following post-training noise exposure, with poorer performance under irregular than regular noise, but no significant effect of noise intensity. Developmental exposure may also affect cognitive performance, as Wang et al. (2026) found poorer colour-discrimination performance under quiet conditions in juvenile cichlids reared under intermittent boat noise for 12 weeks. Furthermore, Vasconcelos et al. (2023) reported changes in anxiety-related and social behaviours in zebrafish following noise exposure, although increased conspecific attraction was not statistically significant. These findings suggest that acoustic effects on behaviour and cognitive performance may depend on species, experimental context, exposure characteristics, and assessment measures. However, how acoustic exposure patterns influence behavioural responses across repeated task performance, and whether fish can use recently acquired information when the original visual cue is no longer available, remain insufficiently understood.

The zebrafish (*Danio rerio*) is an established model in behavioural and cognitive research because of its quantifiable behavioural repertoire and suitability for controlled experimentation (Kalueff et al., 2013). Its shoaling behaviour and responses to conspecifics provide a useful context for investigating social responses and social information use (Mukherjee & Bhat, 2023, 2025; Engeszer et al., 2007; Larsch and Baier, 2018; Nunes et al., 2020). Visual playback provides a standardized means of presenting social stimuli in behavioural experiments. Qin et al. (2014) found that several presentation methods, including live conspecifics, video-recorded fish, and computer-animated images, elicited robust shoaling responses, although stimulus size relative to the focal fish and the number of images presented can influence response strength (Fernandes et al., 2015a). Video playback thus offers a repeatable means of presenting visual social stimuli under controlled conditions. Maze-based tests are widely used to investigate zebrafish behaviour and cognition, including preference, spatial learning, and memory (Benvenutti et al., 2021; Galstyan et al., 2022). Social context can also influence spatial decision-making, as McAroe et al. (2017) found that shoal mates encouraged zebrafish to use location-based rather than response-based strategies. Combining a social visual stimulus with a two-choice maze therefore provides an opportunity to examine responses to a location associated with a social stimulus, while assessing first-arm choice after stimulus removal may help determine whether fish use information about the previously presented location of the social stimulus to guide their choices.

To address these gaps, we investigated behavioural responses and first-arm choices in adult zebrafish performing a repeated T-maze task under different acoustic conditions. By combining behavioural measures across repeated trials with a final choice in the absence of the visual social stimulus, we aimed to examine how acoustic exposure patterns relate to behavioural performance and choices consistent with the use of previously acquired spatial–social information. We predicted that acoustic exposure patterns would influence behavioural responses during the task and choices in the final trial, when the visual social stimulus was no longer available.

## Materials and Methods

### Subjects and housing

A total of 100 adult wild-type zebrafish (*Danio rerio*) of mixed sex (approximately 1:1 female-to-male ratio) and similar body size (approximately 4 cm in total length) were randomly selected from a stock population maintained at the University of Guilan. Fish were housed collectively in a 100-L holding tank equipped with continuous aeration and biological filtration. Water temperature was maintained at 27 ± 1 °C, with a pH range of 7.0–7.5 and a 14:10 h light:dark photoperiod throughout the study. Before behavioural testing, fish were acclimated to laboratory conditions for two weeks following previously described husbandry procedures (Sabet et al., 2015; Shafiei Sabet, 2021). Fish were fed once daily with commercial flake food (Top Fish), and feeding was withheld for 24 h before behavioural testing.

### Experimental apparatus

Behavioural trials were conducted in a custom-built transparent glass T-maze consisting of a start chamber, a central corridor, and two choice arms (Fig. 1). The start chamber measured 10 × 10 × 10 cm and was separated from the central corridor (40 × 10 × 10 cm) by a removable sliding door. The central corridor opened into two identical choice arms, each measuring 20 × 10 × 10 cm. The decision zone was defined as the 10 × 10 × 10 cm area at the junction between the central corridor and the two choice arms, where fish could enter either arm. The water depth in the T-maze was maintained at 7 cm throughout the experiments. The two choice arms were visually distinguished by red and green coloration. The assignment of red and green colours to the two physical sides of the maze was counterbalanced among fish, while the colour arrangement remained unchanged across the three trials for each individual. The social stimulus was consistently associated with the red arm, whereas the physical side on which the red arm was located varied among individuals. Two transparent glass stimulus boxes (10 × 10 × 10 cm) were placed within the choice arms. The box located in the red arm contained an LCD monitor that displayed a video of three shoaling zebrafish, whereas the corresponding box in the green arm remained empty and served as the empty comparison location. Thus, the social stimulus was consistently associated with the red arm, while the physical side assigned to the red arm varied between fish rather than between trials. The shoaling video was recorded prior to the experiments by placing three adult zebrafish in a narrow glass chamber (4 × 10 × 10 cm) that restricted but did not completely prevent their movement. This arrangement encouraged the fish to swim primarily along the horizontal axis of the chamber, allowing the test fish to view the conspecifics predominantly from a lateral perspective, including their full body profile and characteristic swimming movements. The position of the stimulus boxes was modified across the experimental trials as described below. The entire T-maze was positioned on a Styrofoam platform to reduce the transmission of external vibrations. White matte plastic panels surrounded the apparatus to minimize external visual disturbance and maintain consistent visual conditions during testing. Fish behaviour was recorded using an overhead HD camera positioned directly above the centre of the maze.

**Fig. 1.**
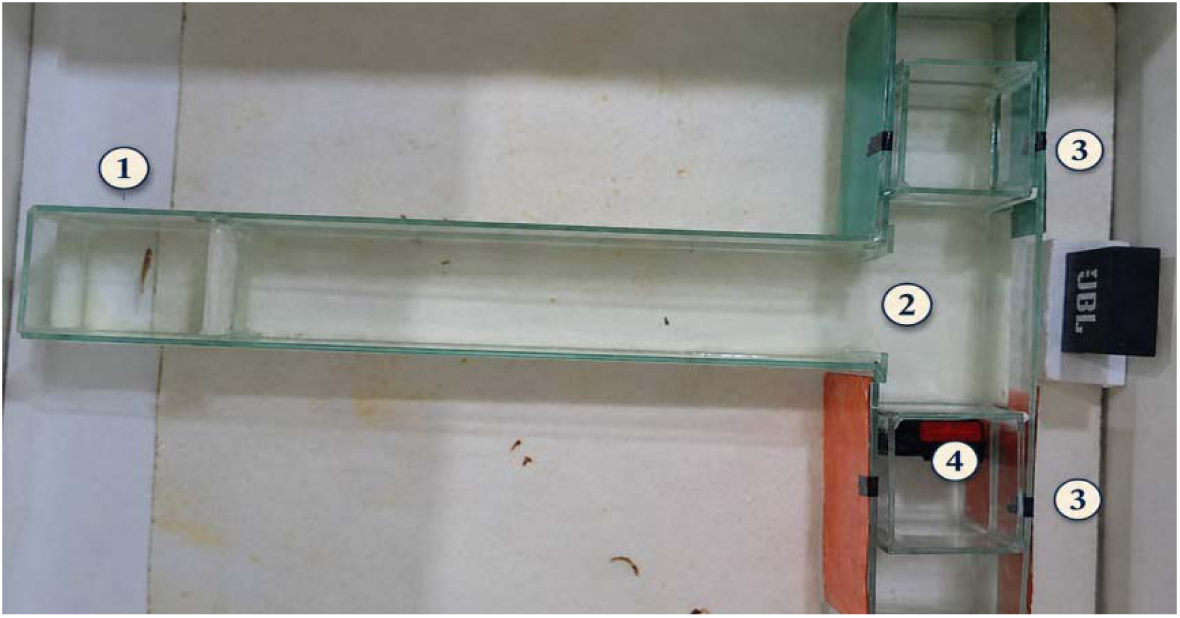
Photograph of the T-maze apparatus showing the start chamber (1), decision zone (2), two choice arms (3), and stimulus box containing the video playback of conspecifics in the red arm (4). The maze was placed on a Styrofoam platform and enclosed by white matte walls. Behaviour was recorded using an overhead HD camera.

### Acoustic stimuli

Acoustic stimuli were generated using Audacity software (version 2.3.0). The noise treatment consisted of broadband noise with a frequency range of 200–4000 Hz. Acoustic playback was delivered using a JBL GO1 Bluetooth speaker mounted on a 2-cm-high Styrofoam stand, positioned 5 cm above the T-maze at the upper junction between the two choice arms. Sound pressure levels (SPL) were measured in the decision zone of the T-maze using a hydrophone connected to an underwater sound recorder, following the procedures described by Shafiei Sabet et al. (2015). SPL was measured five times under each acoustic condition (quiet and noise), and the mean and standard deviation (SD) were calculated for each condition. Acoustic conditions were determined by the assigned treatment group and trial, as described in the Experimental procedure section.

### Experimental procedure

To provide a standardized and controlled social stimulus, a video of three conspecific zebrafish swimming together was used throughout the experiment. The three adult zebrafish were randomly selected and recorded swimming together under standardized conditions. Suitable video segments showing consistent shoaling behaviour without apparent stress-related responses were selected to produce the final social stimulus video. The same video was presented without modification throughout all experimental trials. Using video playback ensured that the social stimulus remained consistent across trials and was independent of changes in the behaviour of live stimulus fish.

Fish were randomly assigned to one of three acoustic treatment groups: Q–Q–Q (QQQ), N–N–N (NNN), and Q–Q–N (QQN). In the QQQ treatment, all three trials were conducted under quiet conditions. In the NNN treatment, noise was presented throughout all three trials. In the QQN treatment, quiet conditions were maintained during the first two trials, whereas noise was introduced only during the third trial. Each fish was assigned to one treatment sequence and tested individually in three successive trials.

The experimental paradigm and some of the behavioural data used in the present study have been reported previously in a book chapter describing the application of the T-maze to investigate noise-related behavioural responses in freshwater fish (Samandar et al., 2026). The previously reported data included latency to reach the decision zone and time spent in the social area. The present study extends this work by incorporating additional behavioural measures, including first-arm choice, arm switching, and freezing duration, and by providing an expanded analysis of behavioural responses across repeated trials.

The experiment consisted of three consecutive trials (Fig. 2), with the overall experimental sequence and timing illustrated in Fig. 3. The same testing procedure was followed in all three trials. At the beginning of each trial, fish were allowed to acclimate in the start chamber for 15 min. The gate was then opened, and each fish was given up to 5 min to reach the decision zone. Latency to reach the decision zone was recorded. Upon entering this zone, the fish was observed for a further 5 min, during which behavioural variables were recorded. Fish that failed to reach the decision zone within 5 min of gate opening were excluded from the behavioural analyses.

**Fig. 2.**
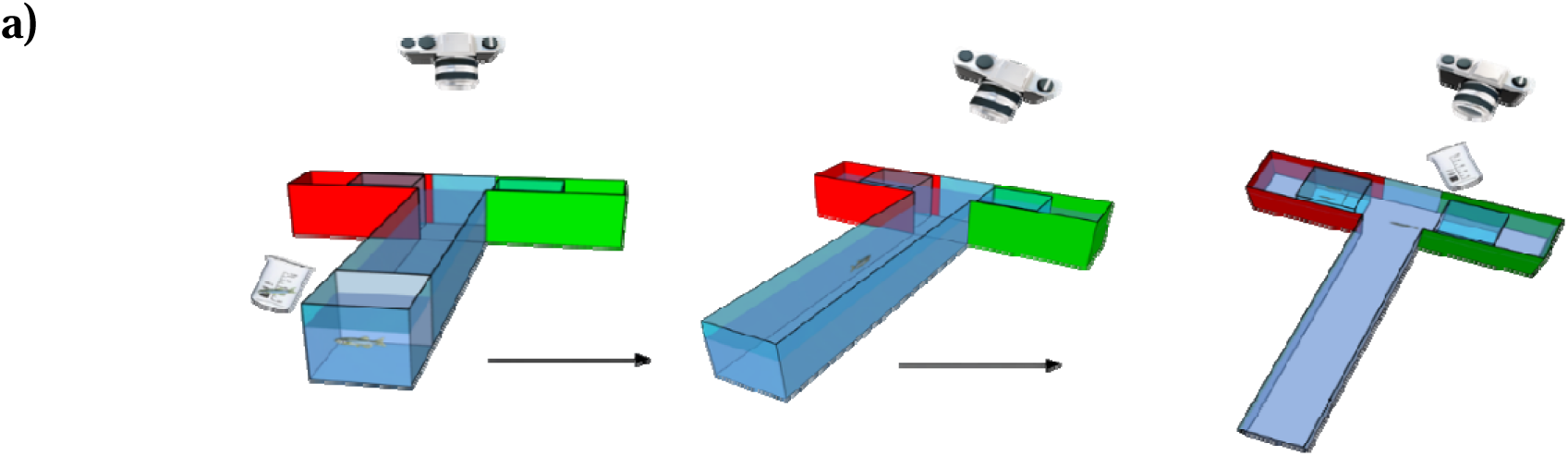
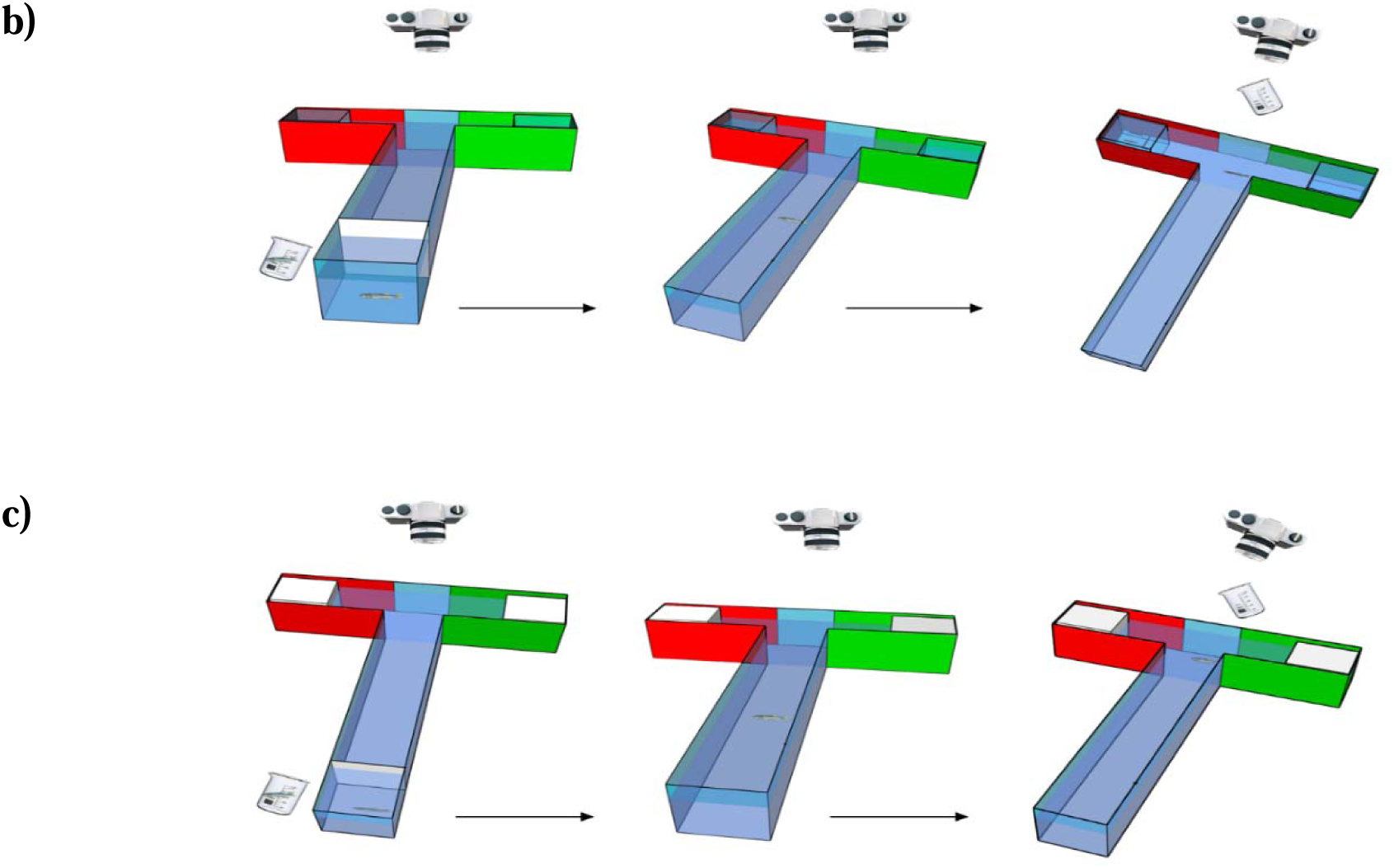
Schematic representation of the three experimental trials. (a) Trial 1: stimulus boxes at the entrance of the arms, with the shoaling video playing in one box. (b) Trial 2: stimulus boxes at the distal end of the arms, with the shoaling video continuing. (c) Trial 3: stimulus boxes at the distal end, both covered with opaque white sheets to remove visual cues.

**Fig. 3.**
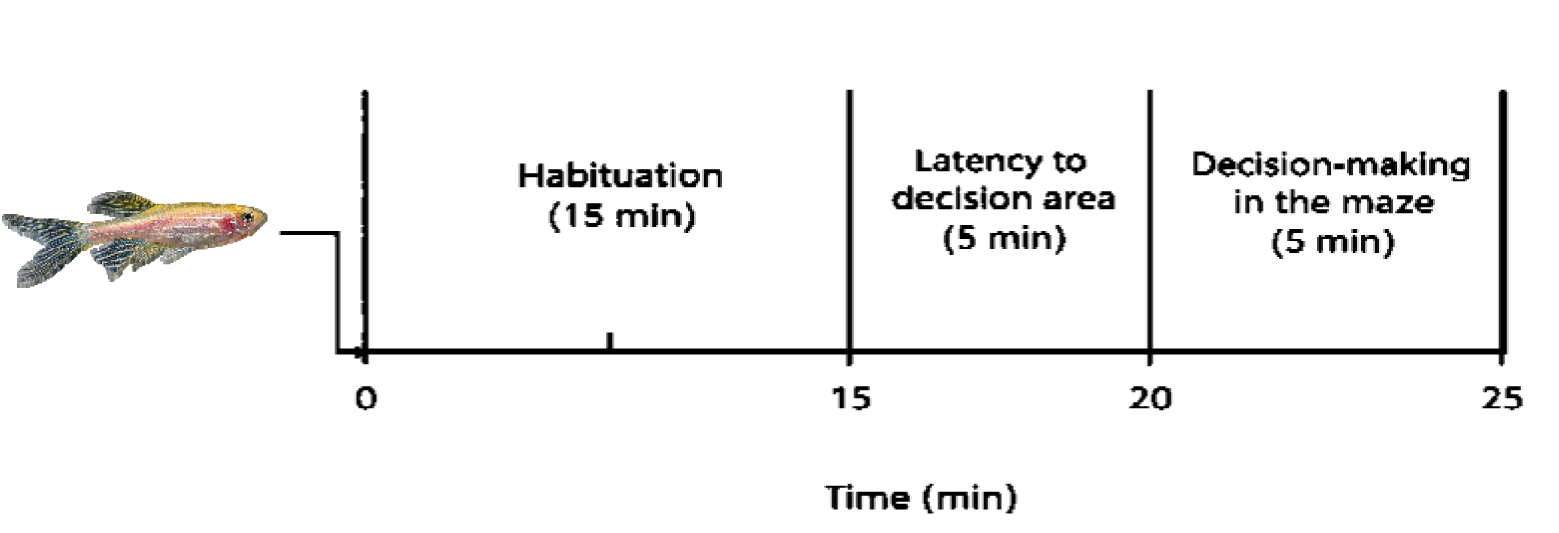
Schematic representation of the procedure and timing of a single trial, including a 15-min acclimation period, a decision period of up to 5 min, and a subsequent 5-min behavioural observation period beginning when the fish entered the decision zone.

Before Trial 1, the stimulus boxes were positioned at the proximal ends of the two choice arms. The box associated with the red arm contained the LCD monitor displaying the shoaling video, whereas the box in the green arm remained empty. Before Trial 2, the stimulus boxes were relocated to the distal ends of the choice arms, while the social video remained visible in the box associated with the red arm. Before Trial 3, the boxes remained at the distal ends of the arms, but opaque covers were placed in front of both boxes to prevent visual access to their contents. This trial was designed to examine whether fish showed a preference for the previously stimulus-associated arm when the visual stimulus was no longer available.

In the NNN group, noise playback began immediately after the 15-min acclimation period, when the gate was opened, and continued throughout the latency period and the subsequent 5-min behavioural observation period. Playback was stopped at the end of the observation period. The same playback schedule was applied to the QQN group, but only during Trial 3; no noise was played during Trials 1 and 2. The QQQ group remained under quiet conditions throughout all three trials.

Following each trial, fish were left undisturbed for approximately 1–2 min before being gently guided back to the start chamber using the gate. Once the fish had entered the start chamber, the gate was closed. The stimulus boxes were then repositioned before Trial 2 or covered before Trial 3, as appropriate. Fish remained in the start chamber during this preparation period, which lasted approximately as long as the box manipulation. No noise was played while fish were being returned to the start chamber or while the apparatus was being prepared for the subsequent trial.

Of the 100 fish initially tested, 10 failed to reach the decision zone within the predefined 5-min period and were excluded from all behavioural analyses. These exclusions comprised six fish from the NNN group, three from the QQQ group, and one from the QQN group. The final sample therefore consisted of 30 fish per treatment group.

### Behavioural measures

To quantify choice behaviour and decision-making responses, fish behaviour was recorded throughout the experiment using a Logitech HD Webcam C525 (Logitech, China). Behavioural variables were subsequently extracted manually from the recorded videos for each experimental trial.

Latency to reach the decision zone **(s)** was defined as the time elapsed from opening the start-chamber gate until the fish first entered the predefined decision zone at the junction of the central corridor and the two choice arms.

Time spent in the social area **(s)** was defined as the cumulative duration spent within a 3 × 10 cm area immediately in front of the stimulus box containing the shoaling video, including any portion of the area overlapping with the adjacent choice arm. The area was defined relative to the position of the stimulus box in each trial. In Trial 3, the corresponding area was assessed after both stimulus boxes had been covered.

Arm switching was defined as the number of transitions between the two choice arms during the 5-min observation period.

Freezing duration **(s)** was defined as the cumulative time during which a fish remained completely motionless, excluding opercular movements. It was recorded continuously from the opening of the start-chamber gate until the end of the 5-min observation period following entry into the decision zone. Thus, the total freezing duration included both the latency period and the subsequent 5-min observation period.

First-arm choice was defined as the identity of the first-choice arm entered by the fish after reaching the decision zone. It was classified as either the arm associated with the social stimulus (red arm) or the opposite arm (green arm).

### Statistical analysis

Behavioural data were manually scored from recorded videos using Windows Media Player (Microsoft, USA) and compiled for statistical analysis. Statistical analyses were performed using R (version 4.6.1) and IBM SPSS Statistics (version 27.0.1). Descriptive statistics and comparative graphs were generated using SPSS. Normality was assessed using the Kolmogorov–Smirnov test. As the behavioural data deviated from normality, non-parametric tests were used to analyse latency, time spent in the social area, arm-switching, and freezing. Within each treatment group, changes across the three trials were assessed using the Friedman test, followed, where appropriate, by pairwise Wilcoxon signed-rank tests with Bonferroni-adjusted P-values. Differences among treatment groups within each trial were assessed using the Kruskal–Wallis test, followed, where appropriate, by pairwise Mann–Whitney U tests with Bonferroni-adjusted P-values.

First-arm choice was analysed using a binomial generalized linear mixed-effects model (GLMM) with a logit link function. First-arm choice was coded as a binary response (0 = green arm; 1 = red arm). Treatment group, trial, and their interaction were included as fixed effects, and fish identity was included as a random intercept to account for repeated observations of the same individuals across trials. Fixed effects were evaluated using likelihood-ratio chi-square tests. Post-hoc pairwise comparisons of estimated marginal means were conducted with P-values adjusted using the Tukey method. Statistical significance was set at P < 0.05.

### Ethical statement

All experimental procedures were approved by the Research Ethics Committee of the University of Guilan (IR.GUILAN.REC.1403.187) and conducted in accordance with the guidelines for the ethical treatment of nonhuman animals in behavioural research and teaching (ASAB Ethical Committee/ABS Animal Care Committee, 2023). Throughout the experiment, fish welfare was monitored, and handling was kept to a minimum and limited to transfers required by the experimental protocol to minimize stress and disturbance.

## Results

### 1. Acoustic validation

To verify the acoustic conditions used in the experiment, sound pressure levels (SPL) were measured in the experimental aquarium under quiet and noise conditions, and their acoustic spectra were compared (Fig. 4). Mean SPL (± SD) was 101.70 ± 0.15 dB re 1 μPa under the noise condition and 96.27 ± 0.02 dB re 1 μPa under the quiet condition, representing a difference of approximately 5.43 dB. Spectral analysis showed that the noise treatment produced higher spectral levels than the quiet condition, particularly across approximately 500–2000 Hz, with several distinct peaks within this frequency range. Above approximately 2000 Hz, the spectral levels under the two conditions became more similar. The frequency range in which elevated spectral levels were observed overlaps with the reported hearing range of zebrafish (Higgs et al., 2002).

**Fig. 4.**
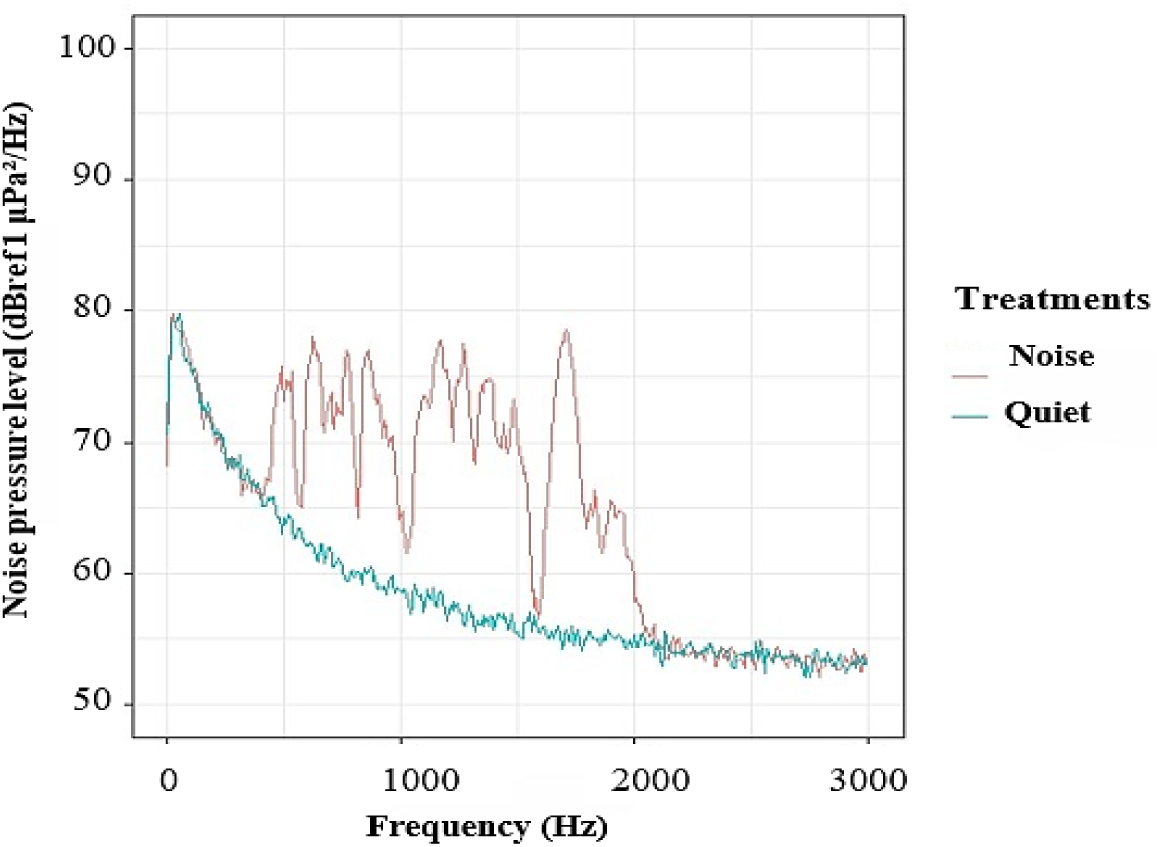
Comparison of the sound pressure power spectral density (PSD) between the noise treatment (red curve) and quiet treatment (blue curve) over the frequency range of 1–3000 Hz. The x-axis represents frequency (Hz), and the y-axis represents sound pressure power spectral density (dB re 1 µPa²/Hz). The figure shows a marked increase in acoustic energy within the reported hearing range of zebrafish.

### 2. Behavioural Responses to Acoustic Treatments

#### 2.1 Latency to Reach the Decision Zone

In the QQQ treatment, latency was highest during trial 1 and decreased in the subsequent trials. The Friedman test indicated a significant difference across trials (χ²(2) = 6.018, p = 0.049, Kendall’s W = 0.10).

Median latency decreased from 29.5 s in trial 1 to 15.5 s in trial 2 (Wilcoxon signed-rank test, Bonferroni-adjusted P = 0.033). The other two pairwise comparisons were not significant. In the QQN treatment, latency varied across the three trials, but the Friedman test indicated no significant difference among trials (χ²(2) = 3.345, p = 0.188, Kendall’s W = 0.06). Consistent with this result, post hoc Wilcoxon signed-rank comparisons with Bonferroni correction revealed no significant pairwise differences between trials (all adjusted p > 0.05).

In the NNN treatment, latency was highest during trial 1 and decreased during the subsequent trials. The Friedman test revealed a significant difference across trials (χ²(2) = 12.407, p = 0.002, Kendall’s W = 0.21). Post hoc Wilcoxon signed-rank comparisons with Bonferroni correction showed that latency was significantly lower in trial 3 than in trial 1 (z = −2.931, adjusted p = 0.009), whereas the comparisons between trials 1 and 2 (adjusted p = 0.093) and between trials 2 and 3 (adjusted p = 0.195) were not significant.

Between-treatment comparisons were conducted separately for each experimental trial using the Kruskal–Wallis test (Fig. 5). No significant difference was detected among QQQ, QQN, and NNN in trial 1 (H(2) = 5.749, *p* = 0.056), trial 2 (H(2) = 2.664, *p* = 0.264), or trial 3 (H(2) = 2.746, *p* = 0.253). The following values are mean ranks from the Kruskal–Wallis tests and are therefore unitless. In trial 1, NNN showed the highest mean rank (54.67), followed by QQQ (42.43) and QQN (39.40). In trial 2, the mean ranks were 51.45 for NNN, 44.45 for QQQ, and 40.60 for QQN. In trial 3, QQN showed the highest mean rank (51.88), followed by NNN (43.10) and QQQ (41.52).

**Fig. 5.**
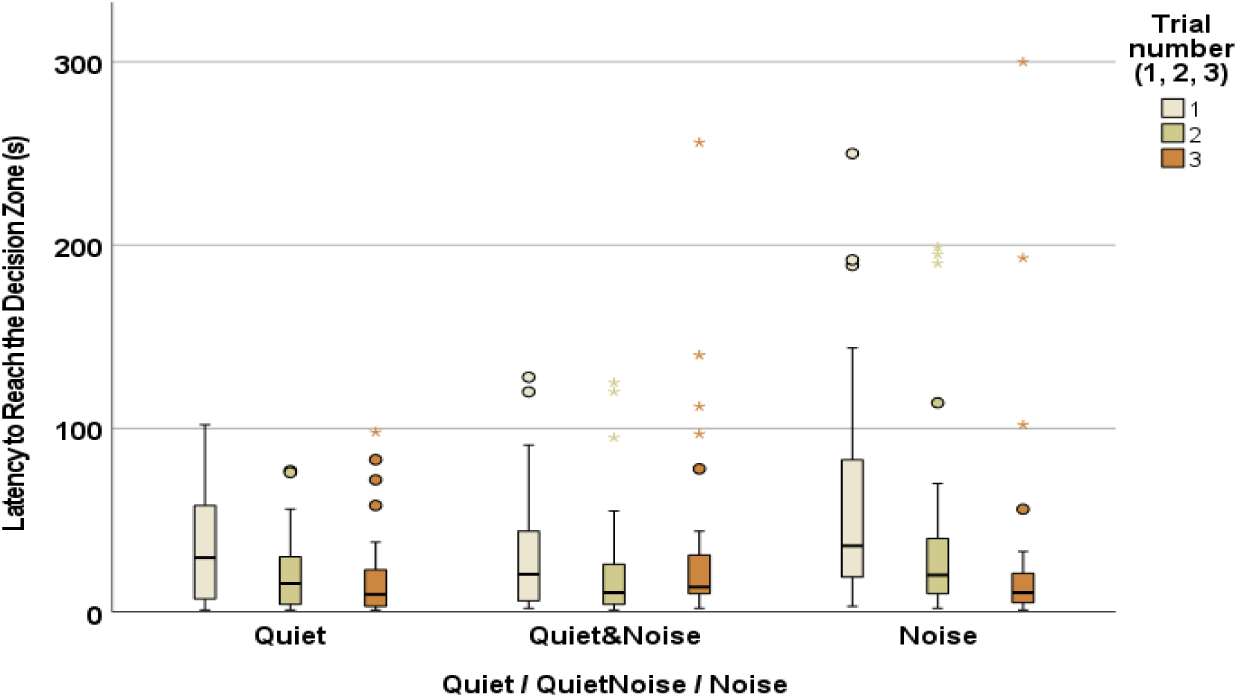
Distribution of latency to reach the decision zone (s) across the three experimental trials within each acoustic treatment. Boxes represent the interquartile range, horizontal lines indicate the medians, whiskers represent the non-outlier range, and individual points indicate outlying observations.

Overall, the Friedman test indicated significant variation in latency across trials under continuous quiet (QQQ) and continuous noise (NNN) conditions, but not under the QQN condition. After Bonferroni adjustment, latency was shorter in trial 2 than in trial 1 in QQQ and shorter in trial 3 than in trial 1 in NNN. No significant pairwise differences were detected in QQN.

#### 2.2 Time Spent in the Social Area

Time spent in the social area varied across trials in all three acoustic treatments (Friedman tests, all with 2 degrees of freedom: QQQ, χ² = 31.20, Kendall’s W = 0.52; QQN, χ² = 35.41, W = 0.59; NNN, χ² = 31.70, W = 0.53; all P < 0.001; Figs. 6 and S1). Within each treatment, fish spent more time in the social area in trials 2 and 3 than in trial 1 (paired Wilcoxon signed-rank tests, all Bonferroni-adjusted P < 0.001). Time spent in the social area did not differ significantly between trials 2 and 3 in QQQ, QQN or NNN (adjusted P = 0.564, 0.300 and 1.000, respectively).

**Fig. 6.**
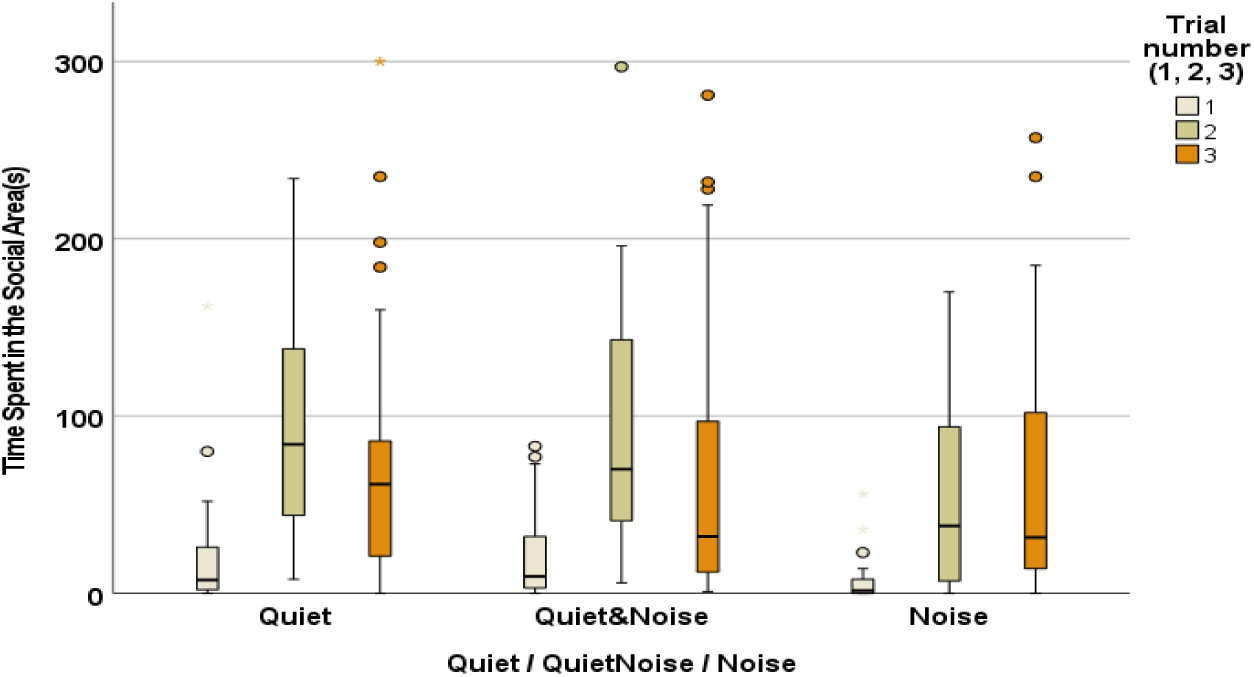
Distribution of time spent in the social area (s) across the three experimental trials within each acoustic treatment. Boxes represent the interquartile range (IQR), horizontal lines indicate medians, whiskers represent the range of non-outlying observations, and circles and asterisks indicate outliers and extreme outliers, respectively.

Between-treatment comparisons showed a significant difference in trial 1 (H(2) = 13.159, *p* = 0.001). Post hoc Mann–Whitney U tests with Bonferroni adjustment indicated that time spent in the social area was significantly lower in NNN than in QQQ (U = 251.5, *z* = −2.95, Bonferroni-adjusted *p* = 0.009, *r* = 0.38) and QQN (U = 230, *z* = −3.28, Bonferroni-adjusted *p* = 0.003, *r* = 0.42), whereas QQQ and QQN did not differ significantly (Bonferroni-adjusted *p* = 1.000). In trial 2, the Kruskal–Wallis test also indicated a significant difference among treatments (H(2) = 8.018, *p* = 0.018). After Bonferroni adjustment, the difference between QQQ and NNN remained significant (U = 276.5, *z* = −2.57, Bonferroni-adjusted *p* = 0.030), whereas the QQN–NNN (Bonferroni-adjusted *p* = 0.882) and QQQ–QQN (Bonferroni-adjusted *p* = 1.000) comparisons were not significant. In trial 3, no significant difference in time spent in the social area was detected among the three treatment groups (Kruskal–Wallis test: H(2) = 1.450, *p* = 0.484).

The boxplots (Fig. 6) illustrate the distribution, median, and variability of time spent in the social area across treatments and trials. Higher central values were generally observed for QQQ and QQN than for NNN during the first two trials, whereas the distributions were more similar among treatments in trial 3, consistent with the absence of a significant between-treatment difference.

#### 2.3 Arm-Switching

Within each acoustic treatment, changes in arm-switching frequency across the three experimental trials were assessed using the Friedman test. No significant differences were detected across trials in QQQ (χ²(2) = 3.875, p = 0.144), NNN (χ²(2) = 2.673, p = 0.263), or QQN (χ²(2) = 2.263, p = 0.323). Consequently, no post hoc pairwise comparisons were performed. Between-treatment comparisons were conducted separately for each experimental trial using the Kruskal–Wallis test (Fig. 7). No significant differences were detected among QQQ, QQN, and NNN in trial 1 (H(2) = 4.177, p = 0.124), trial 2 (H(2) = 1.228, p = 0.541), or trial 3 (H(2) = 1.506, p = 0.471). The boxplots (Fig. 7) illustrate the distribution, median, and variability of arm-switching frequency across treatments and trials. Although some descriptive variation was observed, the statistical analyses provided no evidence of significant differences in arm-switching frequency either across trials within treatments or among treatments at any individual trial.

**Fig. 7.**
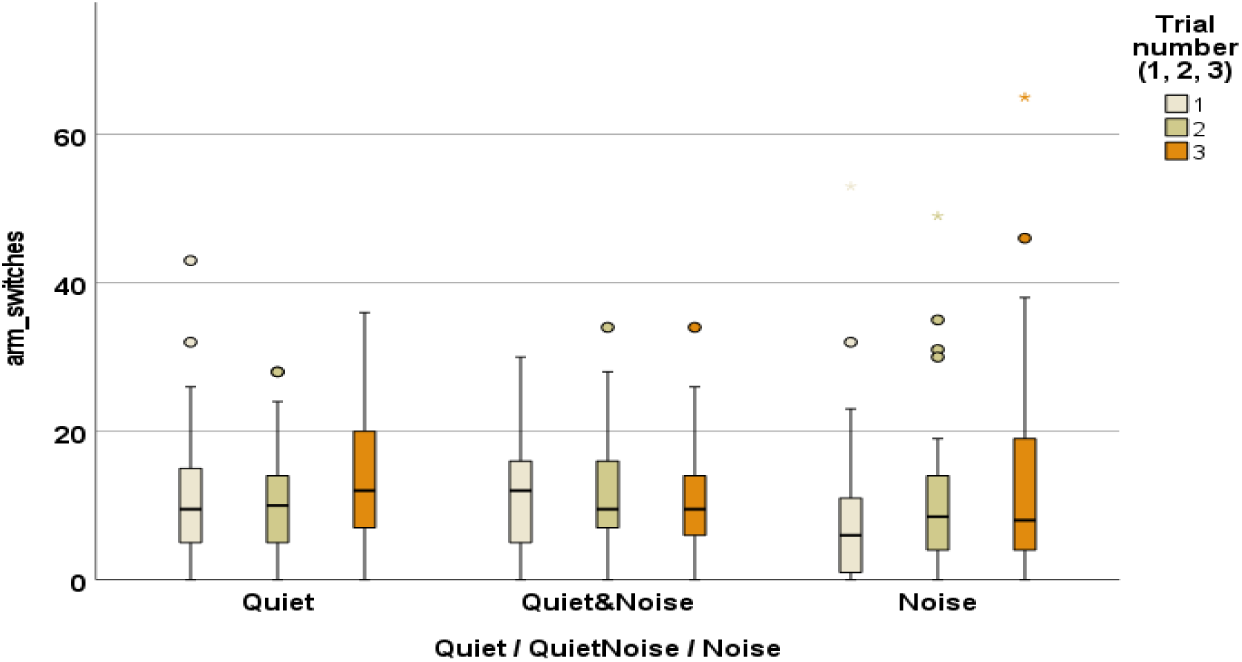
Boxplots showing the distribution of arm-switching frequency across the three acoustic treatments (QQQ, QQN, and NNN) during the three experimental trials. The horizontal line within each box represents the median, the box indicates the interquartile range (IQR), and the whiskers represent the non-outlier range. Individual points indicate outlying observations.

#### 2.4 Freezing

Within-treatment comparisons across the three experimental trials were assessed using the Friedman test. In the QQQ treatment, a significant difference in freezing was detected among trials (χ²(2) = 7.319, p = 0.026). Post hoc Wilcoxon signed-rank comparisons with Bonferroni correction showed that freezing differed significantly between trial 1 and trial 3 (adjusted p = 0.015), whereas the comparisons between trial 1 and trial 2 (adjusted p = 0.606) and between trial 2 and trial 3 (adjusted p = 0.474) were not significant. A significant difference was also detected across trials in the QQN treatment (χ²(2) = 7.309, p = 0.026). Post hoc Wilcoxon signed-rank comparisons with Bonferroni correction showed that freezing differed significantly between trial 1 and trial 3 (adjusted p = 0.009), whereas the comparisons between trial 1 and trial 2 (adjusted p = 0.117) and between trial 2 and trial 3 (adjusted p = 0.945) were not significant. In the NNN treatment, no significant difference in freezing was detected among trials (χ²(2) = 1.143, p = 0.565); therefore, no post hoc comparisons were performed.

Between-treatment comparisons were conducted separately for each trial using the Kruskal–Wallis test. No significant differences in freezing were detected among QQQ, QQN, and NNN in trial 1 (χ²(2) = 1.324, *p* = 0.516), trial 2 (χ²(2) = 0.613, *p* = 0.736), or trial 3 (χ²(2) = 0.137, *p* = 0.934). Consequently, no post hoc comparisons among treatments were required.

The boxplot (Fig. 8) illustrates the distribution, median, and variability of freezing across treatments and trials. Although significant within-treatment differences between trial 1 and trial 3 were observed in QQQ and QQN, the absence of significant between-treatment differences at any trial indicates that these changes were not uniquely associated with acoustic treatment.

**Fig. 8.**
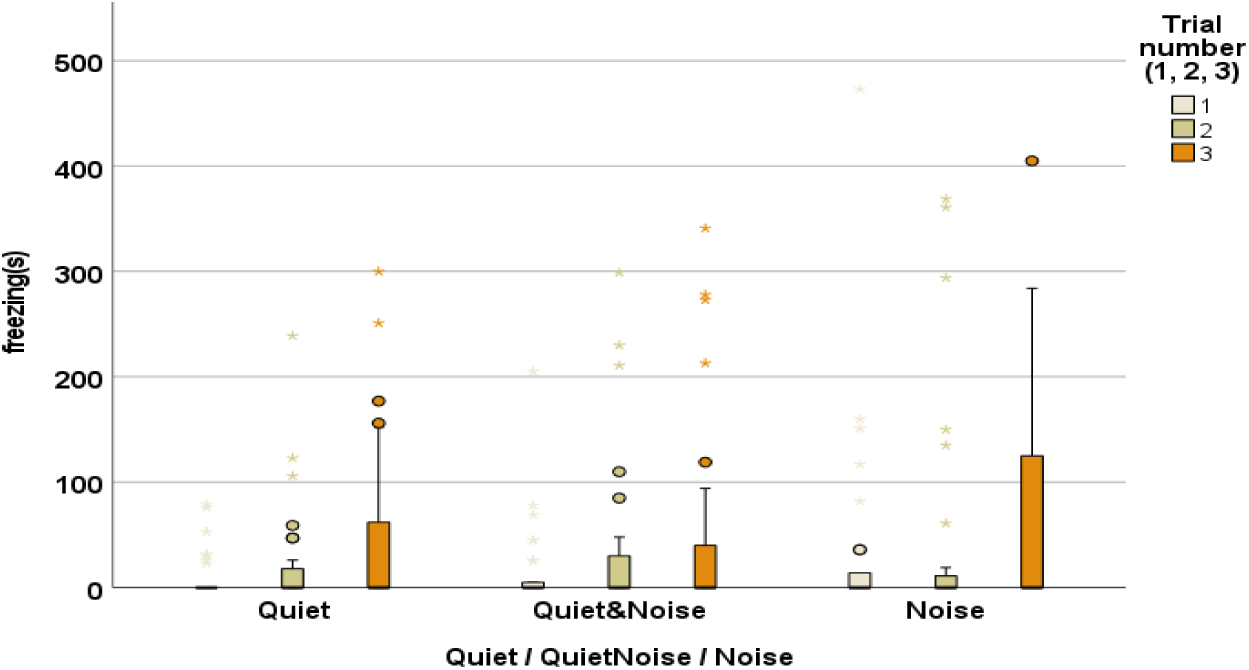
Boxplots showing the distribution of cumulative freezing duration across the three acoustic treatments (QQQ, QQN, and NNN) during the three experimental trials. Freezing duration includes the period from gate opening until the end of the 5-min observation period following entry into the decision zone. The horizontal line within each box represents the median, the box indicates the interquartile range (IQR), and the whiskers represent the non-outlier range. Individual points indicate outlying observations.

### 2.5 First Arm Choice

The binomial generalized linear mixed model (GLMM), with fish identity included as a random effect, revealed a significant main effect of trial on first-arm choice (χ²(2) = 23.04, *p* < 0.001). However, neither the main effect of treatment group (χ²(2) = 3.29, *p* = 0.193) nor the Treatment Group × Trial interaction (χ²(4) = 3.92, *p* = 0.418) was significant. Tukey-adjusted pairwise comparisons of estimated marginal means showed that the probability of choosing the red arm was significantly lower in Trial 1 than in Trial 2 (z = −3.621, adjusted *p* = 0.0009) and Trial 3 (z = −4.716, adjusted *p* < 0.0001), with no significant difference between Trials 2 and 3 (z = −1.449, adjusted *p* = 0.316).

Tukey-adjusted pairwise comparisons within treatment groups showed significant differences between Trial 1 and Trial 2 (*p* = 0.009) and between Trial 1 and Trial 3 (*p* = 0.001) in the Quiet group, but not between Trials 2 and 3 (*p* = 0.670). In the Noise group, red-arm choice differed significantly only between Trial 1 and Trial 3 (*p* = 0.004), whereas the other pairwise comparisons were not significant (*p* = 0.167 and *p* = 0.226). No significant differences among trials were detected in the Quiet&Noise group (all *p* ≥ 0.226).

Comparisons between treatment groups within each trial revealed no significant differences in red-arm choice in Trial 1 (all *p* ≥ 0.200), Trial 2 (all *p* ≥ 0.269), or Trial 3 (all *p* ≥ 0.703). The model-estimated probabilities of choosing the red arm across Trials 1, 2, and 3 were 0.171, 0.578, and 0.691 in the Quiet group; 0.139, 0.347, and 0.578 in the Noise group; and 0.346, 0.577, and 0.577 in the Quiet&Noise group, respectively (Fig. 9). The observed numbers of fish choosing the red arm were 6, 17, and 20 out of 30 in the Quiet group; 5, 11, and 17 out of 30 in the Noise group; and 11, 17, and 17 out of 30 in the Quiet&Noise group, across Trials 1, 2, and 3, respectively.

**Fig. 9.**
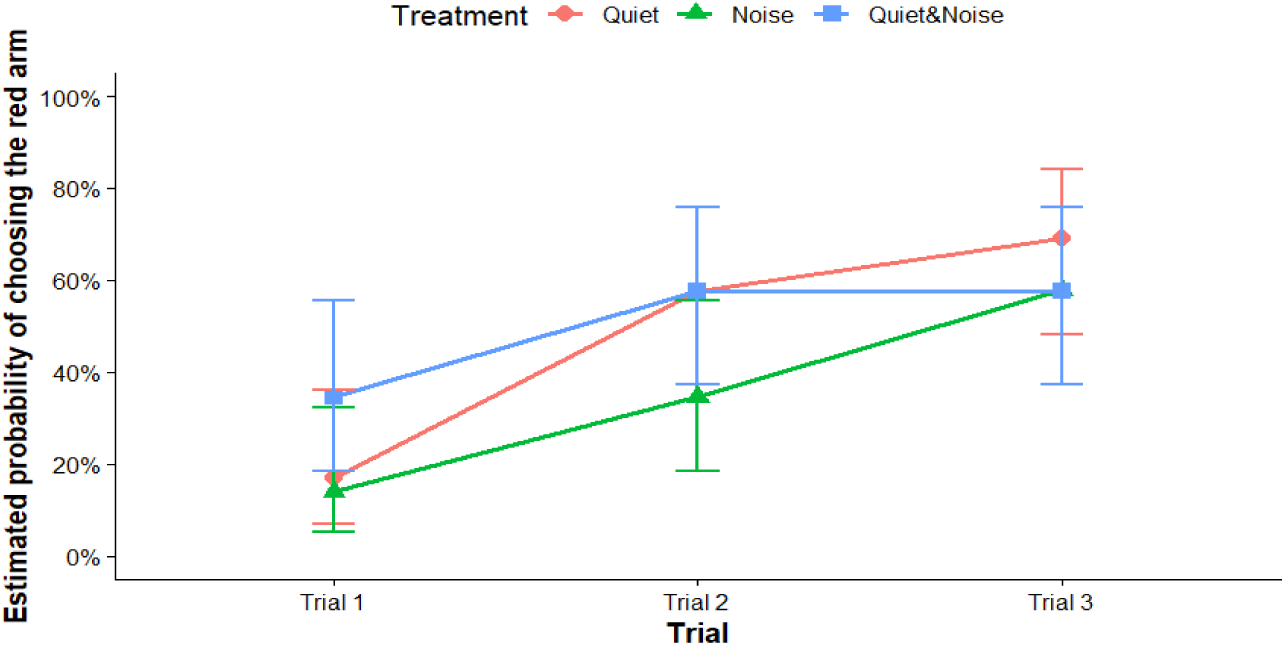
Model-estimated probabilities of choosing the red arm across the three trials in the Quiet, Noise, and Quiet&Noise treatment groups. Error bars represent 95% confidence intervals.

## Discussion

This study examined behavioural responses and first-arm choices in adult zebrafish across three successive T-maze trials under quiet conditions throughout (QQQ), noise throughout (NNN), or noise introduced only during the final trial (QQN). A social video was consistently associated with the red arm during the first two trials and concealed during the third. Responses were assessed through latency to reach the decision zone, social area occupancy, arm-switching, freezing duration and first-arm choice. The clearest treatment-related finding concerned social area occupancy: fish in NNN spent less time in this area than fish in QQQ and QQN during Trial 1, while only the NNN–QQQ difference remained significant after correction for multiple comparisons in Trial 2. No between-treatment difference was detected in Trial 3. In contrast, the probability of initially choosing the red arm increased across trials, but neither the acoustic-treatment effect nor the treatment-by-trial interaction was significant. These findings distinguish trial-related changes in initial arm choice from treatment-related differences in subsequent occupancy of the social area. They indicate that acoustic exposure was associated with some aspects of task performance, without establishing whether the underlying processes involved memory, social motivation, attention or movement.

### Latency, arm-switching and freezing across repeated trials

Latency to reach the decision zone showed significant overall variation across trials in the QQQ and NNN treatments, but not in QQN. Fish reached the decision zone sooner in trial 2 than in trial 1 in QQQ and sooner in trial 3 than in trial 1 in NNN. No pairwise difference was detected in QQN. Despite these within-treatment patterns, latency did not differ significantly among acoustic treatments in any individual trial. Earlier arrival during repeated testing may reflect familiarity with the apparatus or procedure, but does not directly demonstrate faster decision-making or memory retrieval. Previous studies indicate that behavioural responses to noise depend on the exposure regime and experimental context. Blom et al. (2019) reported effects of continuous, but not intermittent, noise on mating behaviour in common gobies, illustrating that the temporal structure of exposure can influence behavioural outcomes. In zebrafish, Al Shuraiqi and Barry (2025) found that the order of noise exposure influenced behavioural responses in a multiple-stressor experiment. Broseghini et al. (2026) further showed that stimulus familiarity and onset abruptness influenced acute responses and recovery in European sea bass. These studies support considering previous acoustic experience and playback onset when interpreting repeated tests. However, our experiment did not independently manipulate familiarity or onset profile, and the absence of between-treatment differences in decision-zone latency does not establish which processes contributed to the observed trial-related changes. Arm-switching showed no significant differences either among treatments or across trials within treatments. This measure describes transitions between arms rather than overall swimming activity or exploration. Fish could alter their proximity to the social stimulus without changing arms, so treatment-related differences in social area occupancy need not be accompanied by changes in switching frequency.

Freezing duration increased from Trial 1 to Trial 3 in QQQ and QQN, but not significantly in NNN, and no between-treatment differences were detected within individual trials. The increase under quiet conditions shows that noise was not necessary for this change. Repeated testing and concealment of the social video may have contributed, although their effects were not separated. Novelty and testing conditions can influence zebrafish freezing (Cachat et al., 2010), but freezing alone does not establish physiological stress. Yang et al. (2026) combined behavioural and physiological measurements to investigate responses to prolonged noise exposure in zebrafish. Comparable physiological measurements were not collected here, so the observed freezing patterns cannot establish an underlying stress response. Across these endpoints, differences in within-treatment significance should not be interpreted as evidence that behavioural changes differed among acoustic treatments.

### Acoustic exposure and responses to the social stimulus

Time spent in the social area provided the clearest evidence of behavioural differences among acoustic treatments. Occupancy was lower in NNN than in both QQQ and QQN during Trial 1, whereas only the NNN–QQQ difference remained significant after correction for multiple comparisons in Trial 2. Because the video was visible during these trials, reduced occupancy could reflect changes in attraction to conspecifics, attention to visual cues or movement within the maze. These explanations cannot be distinguished using occupancy alone. Sekulovski and Miller (2026) showed that environmental history can modify zebrafish attention to social stimuli and reliance on social information. Although their experiment manipulated physical and social predictability rather than noise, it illustrates why stimulus-directed behaviour should not automatically be interpreted as a measure of memory alone.

Previous studies indicate that acoustic disturbance can affect particular components of social behaviour without producing uniform changes across behavioural measures. Neo et al. (2015) reported changes in zebrafish swimming behaviour and group cohesion without spatial avoidance of noisy conditions, while Braga Goncalves et al. (2021) documented changes in affiliation in a cooperatively breeding cichlid. More recently, Clark et al. (2025) found fewer following events in noise-exposed guppy shoals without significant changes in swimming speed or group cohesion. Wang et al. (2025) also reported reduced group cohesion during prolonged boat-noise exposure in juvenile cichlids. These findings provide context for interpreting social area occupancy separately from arm-switching. However, interactions among live conspecifics differ from an individual fish’s response to video playback. Our findings therefore concern occupancy near a standardized social stimulus and do not directly establish changes in social interaction or motivation. No between-treatment difference in occupancy was detected in Trial 3. This does not establish habituation or convergence because the social video was concealed at this stage. Furthermore, the boxes had been relocated between Trials 1 and 2. Trial-related changes therefore combine repeated experience with changes in stimulus position and visibility. Repeated observations with an unchanged visual setup would help determine whether responses to noise diminish over time.

### First-arm choice and the interpretation of memory-related behaviour

The probability of choosing the red, stimulus-associated arm increased from Trial 1 to Trials 2 and 3. Neither the acoustic-treatment effect nor the treatment-by-trial interaction was significant. Thus, initial choice changed across repeated trials without a detectable difference in this pattern among acoustic exposure sequences. During Trial 3, choices were made without direct visual access to the social video and could reflect previous experience with the associated arm. However, an increase relative to Trial 1 does not establish preference above chance.

Zebrafish can retain information about the previous location of a social reward (Fernandes et al., 2015b) and use visual cues and geometric relationships in spatial-memory tasks (Yashina et al., 2019). A recent study provides a relevant comparison: Ghobeishavi et al. (2026) trained zebrafish to associate a red cue with a social reward, applied noise after training, and assessed performance without noise. Noise-exposed fish spent less time in the target arm, which the authors interpreted as potentially reflecting impaired learning or reduced reward value. These alternatives are relevant to interpreting stimulus-directed behaviour in our experiment, although differences in training and exposure procedures limit direct comparison.

Corcoran et al. (2025) assessed associative learning using baseline preferences and subsequent probe tests. Incorporating baseline colour preferences and counterbalanced cue–reward associations would strengthen interpretation in our paradigm, where the social stimulus was always associated with the red arm. The present design cannot separate responses to colour from those arising from its previous social association. Furthermore, the absence of a detectable acoustic-treatment effect on first-arm choice does not establish that memory was preserved under noise. Leduc et al. (2021) likewise reported no significant acoustic-treatment effect on spatial cognitive performance despite changes in other behaviours. In our study, initial choice and subsequent occupancy describe different components of task performance; their contrasting results do not establish that noise selectively affected information use while leaving acquisition or retention intact.

### Methodological limitations and future directions

Several features of the experiment limit generalization. The analyses excluded fish that failed to reach the decision zone within the allotted time, so the findings apply to individuals that completed this response. A single social video standardized stimulus presentation, but did not capture variation among social stimuli. Acoustic characterization was based on sound pressure, leaving particle motion and spatial variation in exposure incompletely characterized. Carbajo et al. (2025) demonstrated that sound-field distributions in experimental tanks depend on frequency, water level and measurement depth. Pla et al. (2025) developed a laboratory system for separately evaluating responses to acoustic pressure and particle motion. Mapping both components across the decision zone and maze arms would improve characterization of the exposure experienced by moving fish and help assess whether spatial variation contributes to occupancy patterns. The results also concern the particular playback level and exposure sequences tested, rather than a general exposure–response relationship. Vindas et al. (2026) found that earlier soundscape conditions influenced subsequent behavioural and neuroendocrine responses in Atlantic salmon. Other studies have shown that responses to noise can change with repeated exposure. For example, juvenile *Dascyllus trimaculatus* no longer showed increased hiding after one and two weeks of repeated motorboat-noise exposure, while their ventilation responses also diminished (Nedelec et al., 2016). Similarly, European seabass showed inter-trial habituation in swimming depth following repeated impulsive sound exposures (Neo et al., 2018). These findings highlight the importance of distinguishing responses to initial noise exposure from those following repeated or prolonged exposure. Considering exposure history and predictability in future experimental designs may help explain variability in fish responses to acoustic disturbance.

Future experiments should counterbalance the colour associated with the social stimulus, specify the interval between the last opportunity to view the video and the subsequent choice, and vary acoustic conditions independently of changes in visual access. Including a control without prior social-stimulus pairing would strengthen interpretation of choices after concealment. Tracking swimming activity and orientation towards the video alongside occupancy would help distinguish changes in movement from attraction or attention. Together, these approaches would clarify which components of task performance are affected by acoustic exposure and whether they involve the use of previously acquired information.

## Conclusion

Acoustic exposure was associated with reduced occupancy of the social-stimulus area during the first two T-maze trials, whereas no between-treatment difference was detected after the video was concealed. Initial choice of the stimulus-associated arm increased across trials, but neither the acoustic-treatment effect nor its interaction with trial was significant. Latency, arm-switching and freezing also showed no significant between-treatment differences within individual trials. These findings distinguish treatment-related differences in social area occupancy from changes in initial arm choice across repeated experience. They do not establish that noise impaired or preserved memory, because the contributions of colour cues, social attraction and previous experience were not isolated. Separating these influences in future experiments would clarify how acoustic disturbance affects behaviour towards social cues and the use of previously acquired information.

### Declaration of generative AI use

ChatGPT (OpenAI) was used during manuscript preparation to assist with English language editing, improving the clarity and coherence of selected sections, and refining the organization of the manuscript. It was also used to assist in developing and refining R scripts for statistical analyses and to support the interpretation and reporting of statistical outputs. The authors reviewed and evaluated all AI-generated suggestions, text, and code, verified the analyses and references, and take full responsibility for the analyses, interpretation of the findings, and final content of the manuscript.

## Data availability statement

The data and R code supporting the findings of this study are provided as Supplementary Material.

---

**Figure S1.**
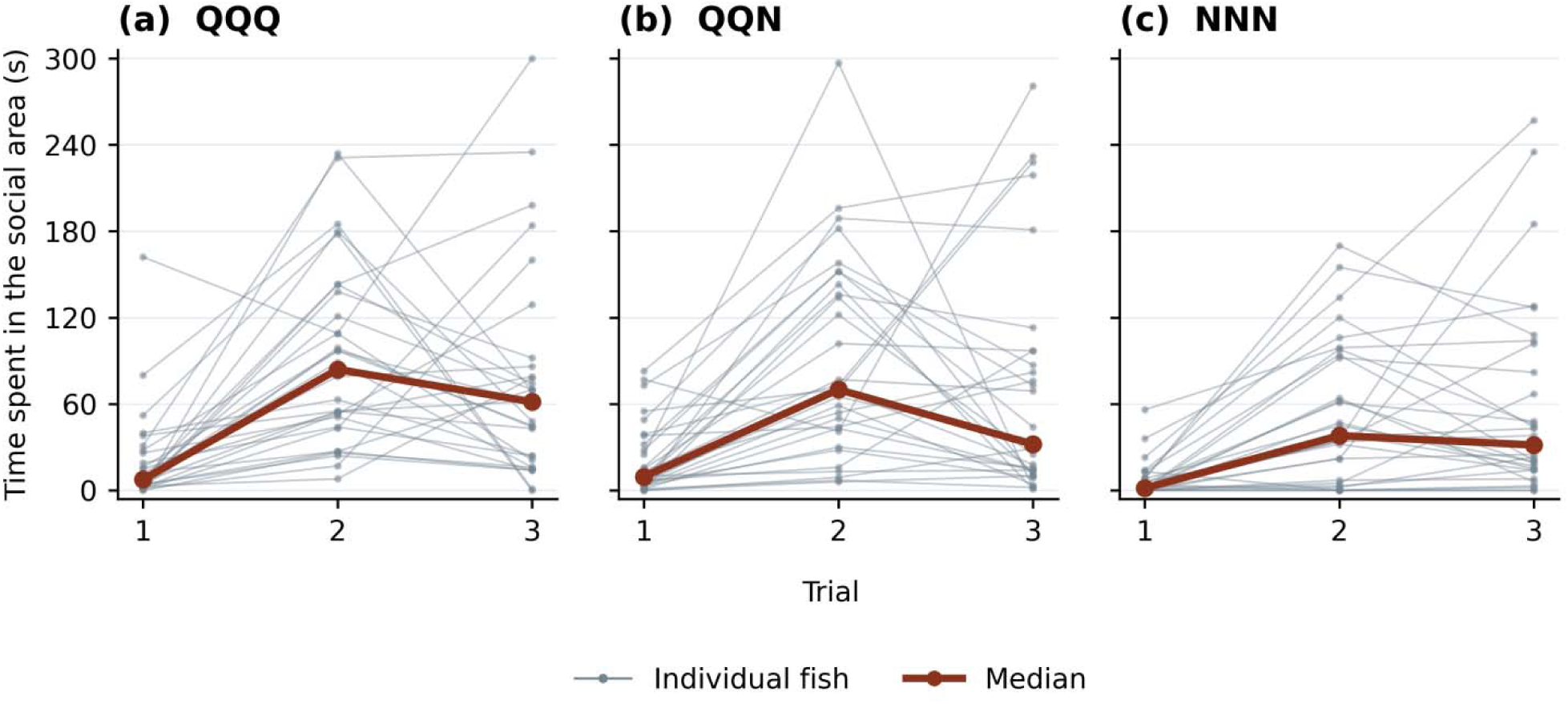
Individual changes in social-area occupancy across three consecutive T-maze trials. Thin lines connect observations from the same zebrafish across trials, and thick lines show the median time spent in the social area in each trial (*N* = 30 fish per treatment). Panels show (a) quiet conditions throughout (QQQ), (b) quiet conditions in trials 1 and 2 followed by noise playback in trial 3 (QQN), and (c) noise playback in all three trials (NNN). The conspecific video was visible in trials 1 and 2. In trial 3, both stimulus boxes were covered, and occupancy was scored in the corresponding area.

## References

Al Shuraiqi, A., & Barry, M. J. (2025). Urban stressors: Interactive effects of noise, light regime and Fluoxetine on zebrafish behavior. Science of the Total Environment, 972, 179101.

ASAB Ethical Committee/ABS Animal Care Committee. (2023). Guidelines for the ethical treatment of nonhuman animals in behavioural research and teaching. Animal Behaviour, 195, I-XI.

Benvenutti, R., Marcon, M., Gallas-Lopes, M., de Mello, A. J., Herrmann, A. P., & Piato, A. (2021). Swimming in the maze: An overview of maze apparatuses and protocols to assess zebrafish behavior. Neuroscience & Biobehavioral Reviews, 127, 761–778.

Blom, E. L., Kvarnemo, C., Dekhla, I., Schöld, S., Andersson, M. H., Svensson, O., & Amorim, M. C. P. (2019). Continuous but not intermittent noise has a negative impact on mating success in a marine fish with paternal care. Scientific reports, 9(1), 5494.

Braga Goncalves, I., Richmond, E., Harding, H. R., & Radford, A. N. (2021). Impacts of additional noise on the social interactions of a cooperatively breeding fish. Royal Society Open Science, 8(7).

Broseghini, A., Bevilacqua, V., Bertotto, D., Bortoletti, M., Colotto, F., Gaggero, S., … & Marinelli, L. (2026). From coordinated to individualized responses: Familiarity and onset abruptness shape reactions to boat noise in European sea bass (*Dicentrarchus labrax*). Aquaculture, 744421.

Brown, C., & Laland, K. N. (2003). Social learning in fishes: a review. Fish and fisheries, 4(3), 280–288.

Bshary, R., Gingins, S., & Vail, A. L. (2014). Social cognition in fishes. Trends in cognitive sciences, 18(9), 465–471.

Cachat, J., Stewart, A., Grossman, L., Gaikwad, S., Kadri, F., Chung, K. M., … & Kalueff, A. V. (2010). Measuring behavioral and endocrine responses to novelty stress in adult zebrafish. Nature protocols, 5(11), 1786–1799.

Carbajo, J., Poveda, P., Ullah, N., & Ramis, J. (2025). Acoustic analysis of fish tanks for marine bioacoustics research. Journal of Marine Science and Engineering, 13(7), 1253.

Clark, M. A., Waples, E., Radford, A. N., Simpson, S. D., & Ioannou, C. C. (2025). Group personality, rather than acoustic noise, causes variation in group decision-making in guppy shoals. Scientific Reports, 15(1), 18801.

Corcoran, J., Storks, L., & Wong, R. Y. (2025). Bold zebrafish (*Danio rerio*) learn faster in a classical associative learning task. Scientific Reports, 15(1), 16331.

Codarin, A., Wysocki, L. E., Ladich, F., & Picciulin, M. (2009). Effects of ambient and boat noise on hearing and communication in three fish species living in a marine protected area (Miramare, Italy). Marine pollution bulletin, 58(12), 1880–1887.

de Souza, J. F., Silveira, M. M., Barcellos, H. H., Barcellos, L. J., & Luchiari, A. C. (2022). Sound stimulus effects on dusky damselfish behavior and cognition. Marine Pollution Bulletin, 184, 114111.

Duan, S., Li, X., Vasconcelos, R. O., Zhao, H., Su, J., Wu, L., … & Li, X. (2026). Underwater Noise Induces Cognitive Impairments in Resource-Directed Exploratory Behaviors in Black Rockfish (*Sebastes schlegelii*) via Disruption of the Microbiota–Gut–Brain and Hypothalamic–Pituitary–Interrenal Axes. Environmental Science & Technology, 60(20), 14262–14275.

Duarte, C. M., Chapuis, L., Collin, S. P., Costa, D. P., Devassy, R. P., Eguiluz, V. M., … & Juanes, F. (2021). The soundscape of the Anthropocene Ocean. Science, 371(6529), eaba4658.

Ebbesson, L. O. E., & Braithwaite, V. A. (2012). Environmental effects on fish neural plasticity and cognition. Journal of Fish Biology, 81(7), 2151–2174.

Engeszer, R. E., Da Barbiano, L. A., Ryan, M. J., & Parichy, D. M. (2007). Timing and plasticity of shoaling behaviour in the zebrafish, *Danio rerio*. Animal behaviour, 74(5), 1269–1275.

Ferrari, M. C., McCormick, M. I., Meekan, M. G., Simpson, S. D., Nedelec, S. L., & Chivers, D. P. (2018). School is out on noisy reefs: the effect of boat noise on predator learning and survival of juvenile coral reef fishes. Proceedings of the Royal Society B: Biological Sciences, 285(1871), 20180033.

Fernandes, Y., Rampersad, M., Jia, J., & Gerlai, R. (2015a). The effect of the number and size of animated conspecific images on shoaling responses of zebrafish. Pharmacology Biochemistry and Behavior, 139, 94–102.

Fernandes, Y., Talpos, A., & Gerlai, R. (2015b). Towards the characterization of short-term memory of zebrafish: Effect of fixed versus random reward location. Progress in Neuro-Psychopharmacology and Biological Psychiatry, 56, 189–195.

Galstyan, D. S., Kolesnikova, T. O., Kositsyn, Y. M., Zabegalov, K. N., Gubaidullina, M. A., Maslov, G. O., … & Kalueff, A. V. (2022). Cognitive tests in zebrafish (*Danio rerio*): T-and Y-mazes. Reviews on Clinical Pharmacology and Drug Therapy, 20(2), 163–168.

Ghobeishavi, A., Salahinejad, A., Bairos-Novak, K.R. et al. The effects of noise intensity and patterning on zebrafish (*Danio rerio*) cognition. Anim Cogn 29, 80 (2026).

Grosenick, L., Clement, T. S., & Fernald, R. D. (2007). Fish can infer social rank by observation alone. Nature, 445(7126), 429–432.

Higgs, D. M., Souza, M. J., Wilkins, H. R., Presson, J. C., & Popper, A. N. (2002). Age-and size-related changes in the inner ear and hearing ability of the adult zebrafish (*Danio rerio*). JARO: Journal of the Association for Research in Otolaryngology, 3(2), 174.

Jia, J., Fernandes, Y., & Gerlai, R. (2014). Short-term memory in zebrafish (*Danio rerio*). Behavioural brain research, 270, 29–36.

Kalueff, A. V., Gebhardt, M., Stewart, A. M., Cachat, J. M., Brimmer, M., Chawla, J. S., … & Schneider, and the Zebrafish Neuroscience Research Consortium, H. (2013). Towards a comprehensive catalog of zebrafish behavior 1.0 and beyond. Zebrafish, 10(1), 70–86.

Karnik, I., & Gerlai, R. (2012). Can zebrafish learn spatial tasks? An empirical analysis of place and single CS–US associative learning. Behavioural brain research, 233(2), 415–421.

Larsch, J., & Baier, H. (2018). Biological motion as an innate perceptual mechanism driving social affiliation. Current Biology, 28(22), 3523–3532.

Leduc, A. O., Costa, J. S. O., do Nascimento Silva, R. R., Winandy, G. S., & de Araújo, C. B. (2021). Spatial cognitive abilities of a tide-pool fish show resilience to noise pollution. Journal of Ethology, 39(2), 225–234.

Lindeyer, C. M., & Reader, S. M. (2010). Social learning of escape routes in zebrafish and the stability of behavioural traditions. Animal Behaviour, 79(4), 827–834.

McAroe, C. L., Craig, C. M., & Holland, R. A. (2017). Shoaling promotes place over response learning but does not facilitate individual learning of that strategy in zebrafish (*Danio rerio*). BMC Zoology, 2(1), 10.

Mukherjee, I., & Bhat, A. (2025). Intra-and inter-species information transfer aids tropical fish shoals in detecting predators and food sources. Behavioral Ecology and Sociobiology, 79(11), 105.

Mukherjee, I., & Bhat, A. (2023). What drives mixed-species shoaling among wild zebrafish? The roles of predators, food access, abundance of conspecifics and familiarity. Biology open, 12(1), bio059529.

Nedelec, S. L., Mills, S. C., Lecchini, D., Nedelec, B., Simpson, S. D., & Radford, A. N. (2016). Repeated exposure to noise increases tolerance in a coral reef fish. Environmental pollution, 216, 428–436.

Nedelec, S. L., Radford, A. N., Gatenby, P., Davidson, I. K., Velasquez Jimenez, L., Travis, M., … & Simpson, S. D. (2022). Limiting motorboat noise on coral reefs boosts fish reproductive success. Nature Communications, 13(1), 2822.

Neo, Y. Y., Hubert, J., Bolle, L. J., Winter, H. V., & Slabbekoorn, H. (2018). European seabass respond more strongly to noise exposure at night and habituate over repeated trials of sound exposure. Environmental pollution, 239, 367–374.

Neo, Y. Y., Parie, L., Bakker, F., Snelderwaard, P., Tudorache, C., Schaaf, M., & Slabbekoorn, H. (2015). Behavioral changes in response to sound exposure and no spatial avoidance of noisy conditions in captive zebrafish. Frontiers in behavioral neuroscience, 9, 28.

Nunes, A. R., Carreira, L., Anbalagan, S., Blechman, J., Levkowitz, G., & Oliveira, R. F. (2020). Perceptual mechanisms of social affiliation in zebrafish. Scientific reports, 10(1), 3642.

Pather, S., & Gerlai, R. (2009). Shuttle box learning in zebrafish (*Danio rerio*). Behavioural brain research, 196(2), 323–327.

Pla, P., de Jong, C. A., van der Schaar, M., Solé, M., & André, M. (2025). AquaVib: enabling the separate evaluation of effects induced by acoustic pressure and particle motion on aquatic organisms. Journal of Marine Science and Engineering, 13(10), 1885.

Popper, A. N., & Hawkins, A. D. (2019). An overview of fish bioacoustics and the impacts of anthropogenic sounds on fishes. Journal of fish biology, 94(5), 692–713.

Purser, J., & Radford, A. N. (2011). Acoustic noise induces attention shifts and reduces foraging performance in three-spined sticklebacks (*Gasterosteus aculeatus*). PloS one, 6(2), e17478.

Qin, M., Wong, A., Seguin, D., & Gerlai, R. (2014). Induction of social behavior in zebrafish: live versus computer animated fish as stimuli. Zebrafish, 11(3), 185–197.

Sabet, S. S., Neo, Y. Y., & Slabbekoorn, H. (2015). The effect of temporal variation in sound exposure on swimming and foraging behaviour of captive zebrafish. Animal Behaviour, 107, 49–60.

Samandar, Z., Bhat, A., Shafiei Sabet, S. (2026). Using a T-Maze to Explore Noise Effects on Decision-Making in Freshwater Fish: A Methodological Approach. In: Popper, A.N., Sisneros, J.A., Lepper, P.A., Vigness-Raposa, K.J. (eds) The Effects of Noise on Aquatic Life IV. Springer, Cham. 10.1007/978-3-031-94229-7_210-2

Sekulovski, B., & Miller, N. (2026). Long-term environmental unpredictability increases social information use in zebrafish. Behavioral Ecology, 37(4), arag064.

Shafiei Sabet, S. (2021). Sound impacts on the behaviour of zebrafish and Lake Victoria cichlids under laboratory conditions. Journal of Vibration and Sound, 10(19), 96–109.

Shettleworth, S. J. (2010). Cognition, evolution, and behavior. *New York*, NY: Oxford.

Slabbekoorn, H., Bouton, N., van Opzeeland, I., Coers, A., ten Cate, C., & Popper, A. N. (2010). A noisy spring: the impact of globally rising underwater sound levels on fish. Trends in ecology & evolution, 25(7), 419–427.

Spence, R., Magurran, A. E., & Smith, C. (2011). Spatial cognition in zebrafish: the role of strain and rearing environment. Animal Cognition, 14(4), 607–612.

Vasconcelos, R. O., Amorim, M. C. P., & Ladich, F. (2007). Effects of ship noise on the detectability of communication signals in the Lusitanian toadfish. Journal of Experimental Biology, 210(12), 2104–2112.

Vasconcelos, R. O., Gordillo-Martinez, F., Ramos, A., & Lau, I. H. (2023). Effects of noise exposure and ageing on anxiety and social behaviour in zebrafish. Biology, 12(9), 1165.

Vindas, M. A., Barrett, L. T., Jacson, L., Fraser, T. W., Vågseth, T., Harvey, M., & Oppedal, F. (2026). Effects of intensity and predictability of the environmental soundscape in Atlantic salmon. Aquaculture, 744450.

Wang, W., Tamin, T., Thevenet, M., Pradeau, A., Fonseca, P. J., Vasconcelos, R. O., … & Beauchaud, M. (2026). Chronic boat noise exposure elevates boldness and anxiety-like behaviour, while impairing learning in juvenile cichlids Maylandia zebra. Anim Cogn 29, 82.

Wang, W., Turco, T., Pradeau, A., Fonseca, P. J., Vasconcelos, R. O., Amorim, M. C. P., … & Beauchaud, M. (2025). Long-Term Boat Noise Effects on Growth and Behavioural Patterns During Early Life Stages of the African Cichlid Maylandia zebra. Freshwater Biology, 70(8), e70077.

Wysocki, L. E., Dittami, J. P., & Ladich, F. (2006). Ship noise and cortisol secretion in European freshwater fishes. Biological conservation, 128(4), 501–508.

Yang, W., Duan, Y., Zhou, T., Zhang, Z., Li, Y., Huang, H., … & Chen, Q. (2026). Anthropogenic Underwater Noise Induces Anxiety-like Behavior in Zebrafish. Animals, 16(4), 536.

Yashina, K., Tejero-Cantero, Á., Herz, A., & Baier, H. (2019). Zebrafish exploit visual cues and geometric relationships to form a spatial memory. IScience, 19, 119–134.

